# RedKinNet: exact selection of unrelated individuals from kinship networks, with selection uncertainty and composition targets

**DOI:** 10.64898/2026.12.18.775252

**Authors:** Paolo Dalena, Sara Geremia, Alberto Caimo, Giulia Barbati, Adamo Pio d’Adamo

## Abstract

**Motivation:** Many genetic analyses require the largest set of mutually unrelated individuals, a maximum independent set of the kinship network. Greedy tools may lose individuals, and enumeration becomes intractable in the large families of genetic isolates. Cohorts have vast numbers of equally large unrelated sets: tools return one without quantifying how arbitrary the choice is, or controlling its composition.

**Results:** RedKinNet splits the network into families and resolves each exactly by dynamic programming, within limits that no family of the real cohort exceeded. It counts the largest unrelated sets, draws one uniformly and gives each individual’s exact probability of selection, quantifying selection uncertainty. It can bring the proportion or mean of a covariate over the selection as close as possible to a target, flagging families where this is not guaranteed. In 30 synthetic cohorts, all selections had maximum size, and counts and probabilities matched exhaustive enumeration wherever feasible. In 1,927 samples from six Italian genetic isolates, delivered without sample exclusions, RedKinNet flagged four likely contaminated ones that merged almost the whole cohort into one family. Without them, it always reached the maximum size, whereas PLINK 2, KDPS and NAToRA retained up to 8, 19 and 12 fewer and plinkQC failed beyond the first degree. Two uniform selections differed in a fifth of their members; allele frequencies varied across them with a standard deviation of about a third of their standard error.

**Availability and implementation:** R package (GPL-3), https://CRAN.R-project.org/package=RedKinNet and https://github.com/ PaoloDalena/RedKinNet, archived at https://doi.org/10.5281/zenodo.24499855.

**Supplementary information:** Supplementary data are available online.

## 1. Introduction

Many analyses of genetic data treat individuals as independent observations. When the sample includes relatives, the genotypes they share are over-represented, so that the sample no longer reflects the allele frequencies of the population (Anderson et al., 2010). Relatedness unknown to the investigator can inflate the rate of false positive associations, particularly in founder populations, which descend from a small number of ancestors (Voight and Pritchard, 2005), and principal component analysis fails to infer ancestry correctly in samples that include relatives (Conomos et al., 2015). Analyses that do not model relatedness are therefore run on a subset of unrelated individuals, which should be as large as possible, since every individual excluded is lost to the analysis.

Relatedness is assessed through the kinship coefficient, the probability that two alleles drawn at random from two individuals at the same position of the genome were inherited from a common ancestor. Its expected value is 1/4 for first-degree relatives (parent and offspring, full siblings), 1/8 for the second degree and 1/16 for the third (first cousins). It is estimated from genome-wide genotypes, typically with the KING-robust estimator, which remains valid when the population is divided into genetically distinct groups, and each pair is assigned to a degree of relationship by comparing its estimate with cut-offs placed between the expected values of adjacent degrees (Manichaikul et al., 2010); Supplementary Section S1 describes the estimator and the cut-offs in more detail. Formally, the selection is a problem in graph theory: individuals are the vertices of a network, two individuals are joined by an edge when they are related at the chosen degree or closer, for instance up to the third degree, and the largest set of mutually unrelated individuals is a maximum independent set (maximum set, for short). Finding one is computationally hard in general, but kinship networks decompose into *families*, their connected components, which can be resolved one at a time. The difficulty concentrates in genetic isolates, populations that descend from few founders with little immigration, where third-degree families can include hundreds of members connected by many lines of descent.

Several tools perform this selection. KING adds the members of each family in the order of their number of unrelated members (kinship below 0.022), skipping those related to someone already selected (Manichaikul et al., 2012); PLINK 2 (Chang et al., 2015) removes one member of each related pair with a greedy algorithm that does not guarantee an optimal result; NAToRA and KDPS also use heuristics (Leal et al., 2022; Gu et al., 2025), and PC-AiR selects unrelated individuals representative of all ancestries rather than the largest set (Conomos et al., 2015). PRIMUS enumerates the maximal unrelated sets of each family, switching to an approximation above 60 to 500 members depending on density, and can weight the choice by criteria (Staples et al., 2013); plinkQC searches for maximum sets with the enumeration of the igraph library, written in C, and chooses among them by sample quality (Syed et al., 2026; Csárdi and Nepusz, 2006).

Three limitations remain. First, existing tools guarantee the largest selection only by enumeration, whose cost grows exponentially with the size of a family, whereas greedy methods are fast but may retain fewer individuals than possible. Second, a cohort usually has an astronomical number of maximum sets, all equally large; tools return one, chosen by the order of their operations, by a random draw over an unspecified distribution, or by a criterion. FastIndep can return several equally large sets, not necessarily maximum or uniform; its authors proposed alternative sets of markers to check whether an analysis depends on the choice (Abraham and Diaz, 2014). Since downstream results depend on which individuals are analysed, this arbitrariness is a source of variation that has not been quantified. It resembles the arbitrary choices made in processing data, such as exclusion criteria, whose effect multiverse analysis assesses by repeating an analysis over all reasonable alternatives (Steegen et al., 2016). Third, the criteria of existing tools choose the maximum set of each family separately. This suffices for preferences that add up over individuals, such as retaining as many cases as possible, but not for targets on the selection as a whole, such as an equal number of women and men or a given mean age, for which the best choice in one family depends on the choices in all the others, as in the design of matched observational studies (Zubizarreta, 2012).

We present RedKinNet, an R package that finds maximum sets exactly by variable elimination, a form of dynamic programming that resolves a family by eliminating its members one at a time. It counts the maximum sets, draws among them uniformly at random and gives the exact probability that each individual is selected; it brings a proportion or mean over the whole selection as close as possible to a target, and shows how much closer to the target the selection can get by giving up individuals; and it flags duplicated and contaminated samples, which distort the network. We validate it on synthetic cohorts, where the correct answer is known, and apply it to a real cohort of 1,927 samples from six genetic isolates in north-eastern Italy.

## 2. Methods

RedKinNet turns the estimated kinship of a cohort into a network, checks it for problematic samples, and selects unrelated individuals at random among the largest selections, by preferences for individuals, or towards a target composition of the whole selection (Figure 1). Algorithmic details are given in Supplementary Sections S2 to S4.

**Figure 1.**
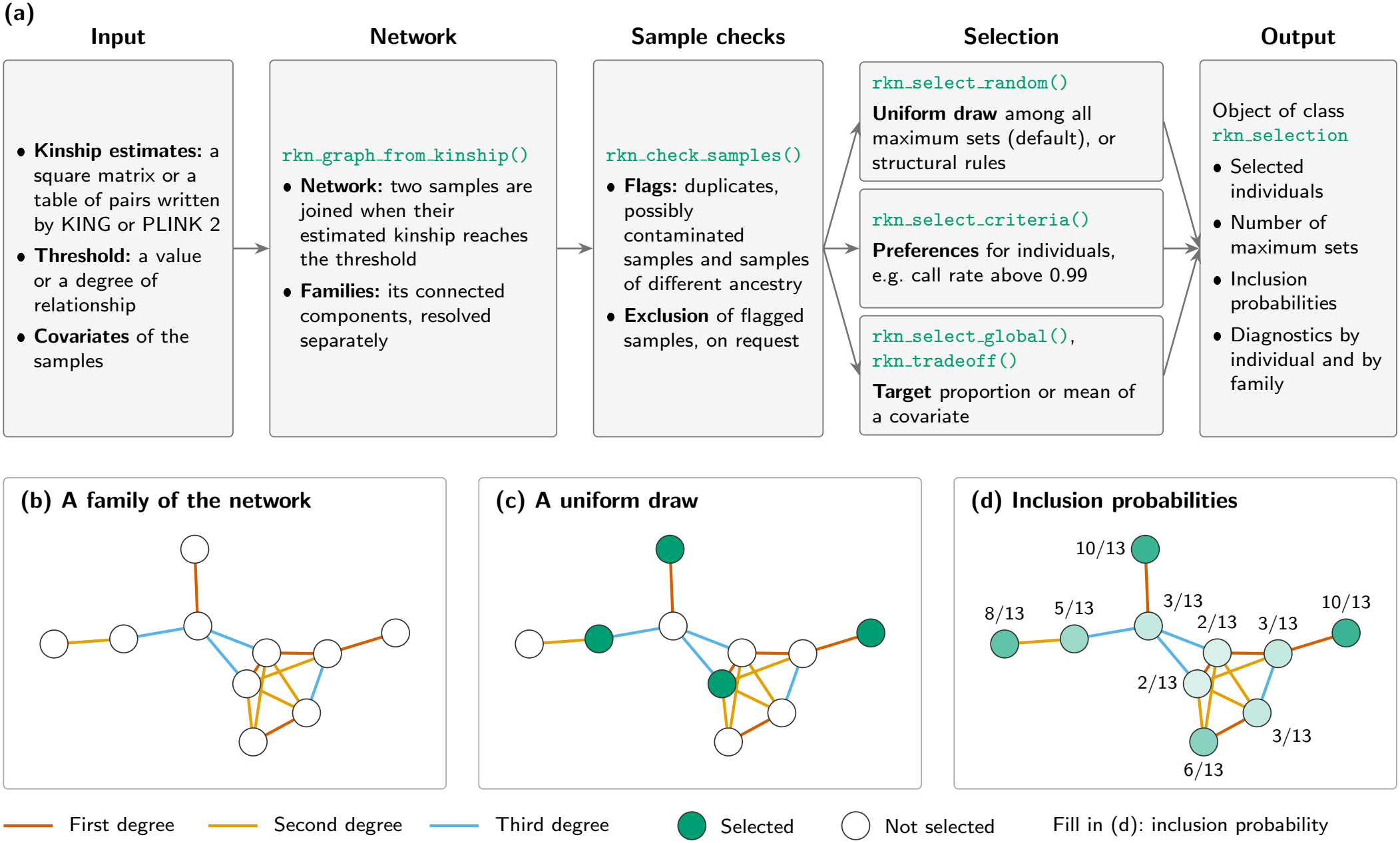
Workflow of RedKinNet. (a) Functions of the package, from the kinship estimates to a selection. (b) A family of ten members of the synthetic example data of the package, at the third-degree threshold, after excluding the sample flagged as contaminated; edges are coloured by the degree inferred from the estimated kinship. (c) One of the 13 largest sets of mutually unrelated members of the family, drawn uniformly at random. (d) The exact probability that each member is selected: a label *k/*13 means that *k* of these 13 sets contain the member; the probabilities add up to 4, the size of each set.

### 2.1 Kinship network, families and sample checks

Let *V* be a cohort of *n* samples and 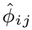 the estimated kinship of samples *i* and *j*. For a threshold *t*, the kinship network *G_t_* = (*V, E_t_*), with *E_t_* = {{*i, j*}: *i* ≠ *j,* 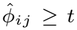}, joins two samples when their estimated kinship reaches the threshold (`rkn_graph_from_kinship()`). The threshold is a number or the name of a degree—duplicate, first, second or third—which stands for the KING cut-off of that degree (Supplementary Table S1). The input is a square kinship matrix or a table of pairs written by KING or PLINK 2 (Manichaikul et al., 2010; Chang et al., 2015); samples without relatives, often absent from such tables, can be supplied separately. A set *S* ⊆ *V* is *unrelated* when it is an independent set of *G_t_*, that is, when no two of its members are joined. A *family* is a connected component of *G_t_*; since no edge joins two families, they are resolved separately.

The check (`rkn_check_samples()`) flags the pairs above the duplicate cut-off, with a kinship of about 1/2, which are samples genotyped twice or monozygotic twins. A sample contaminated with DNA from another individual shares alleles with many members of the cohort and can join many otherwise unrelated families into one; the check looks for such outlying vertices (Akoglu et al., 2015), described by the number *r_i_* of samples related to *i* and by its mean kinship 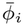 with the samples it is *not* related to, which contamination raises and true relatives do not. With both features standardised by the median and the median absolute deviation (Supplementary Section S2), a sample is flagged as possibly contaminated when the robust *z*-scores satisfy 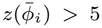 5 and *z*{log(1 + *r_i_*)}*>* 3, or *z*{log(1 + *r_i_*)}*>* 5 when only related pairs are listed, and as possibly of different ancestry when 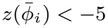, since strongly negative KING estimates indicate distinct populations (Manichaikul et al., 2010). The check reports the size of the largest family without each flagged sample; nothing is removed unless requested.

### 2.2. Maximum sets and the exact engine

A *maximum set* of a family *F* is an unrelated subset of the largest possible size, *α*(*F*), not to be confused with a *maximal* set, to which no member can be added but which may be smaller. The maximum sets of the cohort, of size *α*(*G_t_*) = ∑*_F_ α*(*F*), are the unions of one maximum set per family, so that their number *N* (*G_t_*) = ∏*_F_ N* (*F*), where *N* (*F*) is the number of maximum sets of *F*, grows exponentially with the number of families that offer alternatives.

Within a family, a selection is an assignment *x* ∈ {0, 1}*^F^* with *x_u_x_v_* = 0 for every related pair {*u, v*}, of weight ∑*_v_ w_v_x_v_*; with unit weights the weight is the size. RedKinNet finds the largest weight, and counts the selections that attain it, by variable elimination (Dechter, 1999). The members are eliminated one at a time, in an order chosen greedily to keep the tables small (Supplementary Section S3.2; worked example in Section S3.4). When a member *v* is eliminated, all that matters about it and about the members eliminated before it is summarised in a table, called a *message* because it is passed on to one of the relatives of *v* still present. For each assignment of these relatives, its *scope ∂v*, the message records the largest weight *s* attainable by the members already eliminated and the number *c* of their selections that attain it. With (*s_b_, c_b_*) the combination of the messages received by *v* under *x_v_* = *b*, weights adding and counts multiplying,

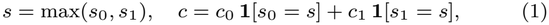

and the last member yields *α*(*F*) and *N* (*F*). A message has 2^|*∂v*|+1^ entries, so that time and memory grow as *n_F_* 2^*w*+1^, where *n_F_* is the size of the family and *w* = max*_v_* |*∂v*| the width of the ordering, rather than exponentially in *n_F_*. A family is computed exactly when *w* ≤ 20, or when its tables hold at most 2^25^ entries in all, about 1.5 GB. Beyond these limits, the engine can still find one maximum set after a reduction: a member *v* can be removed when it has a relative *u* whose relatives are all relatives of *v*, since exchanging *v* for *u* never makes a selection smaller (Fomin et al., 2009); Supplementary Proposition S1 gives the proof. The reduction preserves the largest size but not all the maximum sets, so the set found is not drawn uniformly among them; if the family still exceeds the limits after the reduction, the selection stops with an error.

### 2.3. Uniform draw and inclusion probabilities

The messages allow a maximum set to be drawn uniformly at random by visiting the members in reverse elimination order (Jerrum et al., 1986): when *v* is visited its scope is decided, and *v* is selected with probability

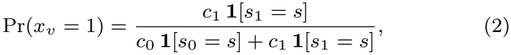

with the quantities of (1) at the decided scope. Each maximum set of *F* is then drawn with probability 1*/N* (*F*), and independent draws in the families give a uniform draw among the *N* (*G_t_*) maximum sets of the network. This is the default of `rkn_select_random()`. With `uniform = FALSE`, families are resolved instead by structural rules (Supplementary Section S3.1). The rules always give a maximum set and a reason for each decision, but they fix choices that some maximum sets make differently, so that the draw is no longer uniform. For example, on a path of six relatives, only two of the four maximum sets can be selected (Supplementary Figure S2). Families beyond the limits of the engine are also resolved by these rules, which leave to the engine only the members they cannot decide, and are reported. A second pass in reverse order gives the inclusion probability of each member,

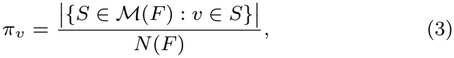

where *M*(*F*) is the set of maximum sets of *F*. Only the members with 0 *< π_v_ <* 1 are actually chosen by the draw, and two independent uniform draws *S*_1_ and *S*_2_ differ, on average, in

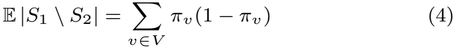

selected individuals, a direct measure of how arbitrary the selection is.

### 2.4. Preferences for individuals

Criteria (`rkn_select_criteria()`) prefer values of a covariate above or below a cut-off (e.g. a call rate above 0.99) or a given level (e.g. cases over controls). Maximising the number of selected members who satisfy a criterion is a weighted version of the same problem, solved by the engine with integer weights that rank selections by size and then by up to two criteria, ties being broken by the uniform draw. By default criteria decide only the choices left open by the structural rules, which takes a third to a half of the time and gives a reason for each decision; with `optimal = TRUE` they choose among all the maximum sets, which guarantees the best one.

### 2.5. Composition targets and trade-off

A target on the composition of the whole selection (e.g. equal numbers of women and men) does not add up over families, since the best choice within one family depends on the members selected in the others. For example, consider ten unrelated women and ten related pairs, each of a woman and a man: every maximum set has 20 members and is half women only if it contains the man of every pair, whereas with ten unrelated men in place of the women it would have to contain the woman of every pair. For a selection *S*, let *C* be the number of selected individuals in the category of interest, or the sum of their values of a numeric covariate, *M* the number with a missing value, and *J* = *α*(*G_t_*) − |*S*| the number of individuals given up. Among the selections with *J* at most a maximum loss *L* (`max_loss`, zero by default), `rkn_select_global()` takes those closest to the target proportion *p*, |*C/*(|*S*| − *M*) − *p*|, or to a target mean, then the largest, and draws uniformly among them.

For each family, the engine counts its unrelated subsets of size *α*(*F*) − *j, j* ≤ *L*, by their totals (*c, m*), with tables indexed by size and total in place of single numbers. Families are then combined one at a time,

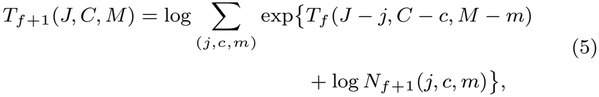

where *T_f_* is the logarithm of the number of selections from the first *f* families with given totals and *N*_*f*+1_(*j, c, m*) the counts of family *f* +1. Drawing the best totals in proportion to their counts, and the choice of each family going back, makes the selection uniform among the optimal ones. A family that exceeds the budget of the composition tables contributes only its maximum sets with the extreme totals, exact within the limits of the engine, and those of 100 uniform draws, and is reported as inexact. Numeric covariates are rounded to a grid of resolution *ρ*, by default one year for ages, which moves the selected mean from the best attainable by at most *ρ*.

Giving up individuals can bring the composition closer to the target. From the final table of (5), `rkn_tradeoff()` reports, before any selection, the range of compositions attained with *J* = 0, 1, 2, 4*, …* individuals given up, which guides the choice of `max_loss`; the range is not an uncertainty interval but the span of the compositions of selections that exist.

### 2.6. Implementation

RedKinNet is an R package (R Core Team, 2026), built on igraph (Csárdi and Nepusz, 2006) and released under the GNU General Public License (version 3 or later). Every selection function returns an object of class `rkn_selection`, with `print, summary` and plot methods and diagnostics for each individual and each family. Random choices are reproducible through a seed, from which an independent seed is drawn for each family.

## 3. Results

### 3.1. Validation on synthetic cohorts

Synthetic cohorts were simulated from pedigrees in three scenarios (Supplementary Section S5): population cohorts of 5,000 samples, in which most samples have no relative, as in biobanks; family studies of 2,000 samples, with families of tens of members; and genetic isolates of 1,920 samples from six villages simulated over ten generations, modelled on the real cohort of Section 3.2 but with larger and more intricate families. Estimates added noise to the pedigree kinship, every sample had a sex, an age and a call rate, and five duplicated and five contaminated samples were planted in each cohort. Ten cohorts per scenario were analysed at the first-, second- and third-degree thresholds. Every selection was compared with integer programming, solved with lp_solve (Berkelaar, 2024), for the maximum size and the range of composition, and with enumeration by igraph for the counts and inclusion probabilities in all the families of up to 20 members. To test uniformity, 2,000 selections were drawn with different seeds by the uniform draw and by the structural rules in 24 synthetic families with many maximum sets; equal frequencies were tested in each family by a chi-square test at the 0.001 level, and the *p*-values of the uniform draws compared with the uniform distribution by a Kolmogorov–Smirnov test. The package itself is tested against brute-force enumeration on all the 996 non-isomorphic connected graphs of up to seven vertices.

All the 540 selections contained no related pair and were of maximum size, including those in the isolates at the third degree, whose largest families had from 604 to 1,624 members, and the counts and inclusion probabilities were identical to those obtained by enumeration in all the 28,773 families tested (Table 1). The ranges of composition were exact, and the selected composition the closest to the target, in every population cohort and family study and in the isolates at the first two degrees, also when some families exceeded the budget of the composition tables and contributed only their extreme maximum sets. In the isolates at the third degree, the largest families were too intricate even for their extremes to be found exactly: one half of women was still reached as closely as possible in all ten replicates, but the reported range of the mean age excluded 50 years, which was missed by 0.4 to 2.9 years although selections of maximum size reaching it existed.

**Table 1.** Correctness checks on the synthetic cohorts, over ten replicates. Largest family: median size of the largest family. Selections: selections without related pairs and of maximum size, out of six per replicate (structural rules, uniform draw, criteria, criteria over all maximum sets, two composition targets). Families: families of 2 to 20 members whose counts and inclusion probabilities matched enumeration. Composition targets, half women and a mean age of 50 years: replicates in which the range reported by `rkn_tradeoff()` matched integer programming (Range), the selected composition was the closest to the target according to integer programming (Optimal), and every family was computed exactly (Exact).

|  |  |  |  |  | Proportion of women |  |  | Mean age |  |  |
| Scenario | Threshold | Largest family | Selections | Families | Range | Optimal | Exact | Range | Optimal | Exact |
|---|---|---|---|---|---|---|---|---|---|---|
| Population cohort | First degree | 4.5 | 60/60 | 4,266 | 10 | 10 | 10 | 10 | 10 | 10 |
|  | Second degree | 7 | 60/60 | 6,967 | 10 | 10 | 10 | 10 | 10 | 10 |
|  | Third degree | 8 | 60/60 | 8,627 | 10 | 10 | 10 | 10 | 10 | 10 |
| Family study | First degree | 36.5 | 60/60 | 2,552 | 10 | 10 | 10 | 10 | 10 | 10 |
|  | Second degree | 48 | 60/60 | 949 | 10 | 10 | 10 | 10 | 10 | 7 |
|  | Third degree | 48 | 60/60 | 850 | 10 | 10 | 2 | 10 | 10 | 0 |
| Genetic isolate | First degree | 26.5 | 60/60 | 3,932 | 10 | 10 | 10 | 10 | 10 | 9 |
|  | Second degree | 461 | 60/60 | 580 | 10 | 10 | 5 | 10 | 10 | 0 |
|  | Third degree | 864.5 | 60/60 | 50 | 2 | 10 | 0 | 0 | 0 | 0 |

The 24 families had 6 to 19 members and 8 to 30 maximum sets (Figure 2). Under uniform draws, no test rejected equal frequencies of the maximum sets, the smallest *p*-value being 0.0098, the *p*-values were compatible with a uniform distribution (*p* = 0.61), and every maximum set was drawn. Under the structural rules, the frequencies departed from equal probabilities in 14 of the 24 families (*p <* 0.001): in each of them some maximum sets were never drawn, up to 16 of 20, and the most frequent set was drawn up to 5.4 times as often as expected under uniformity.

**Figure 2.**
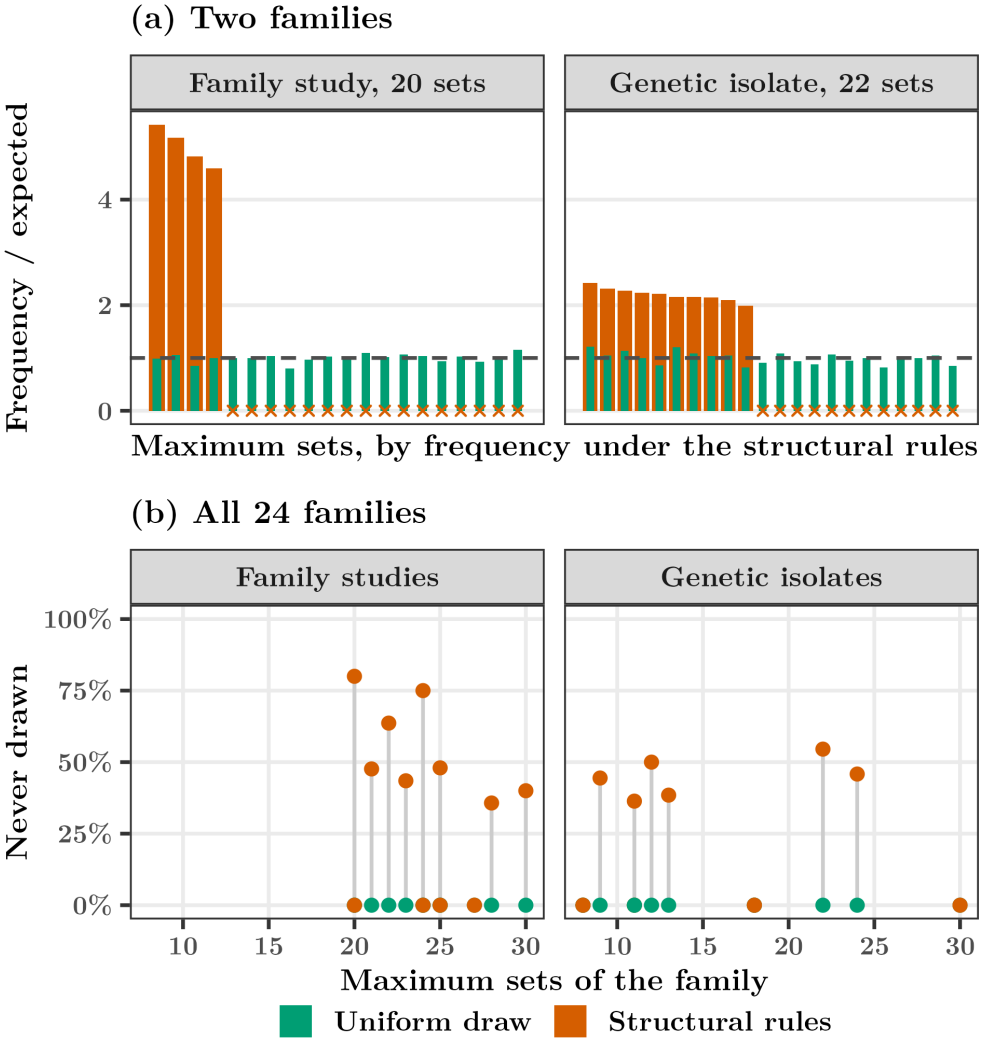
Frequencies of the maximum sets in 2,000 selections per synthetic family, by uniform draw and by the structural rules. (a) Two families, from a family study and from a genetic isolate: frequency of each maximum set relative to that expected if all were equally likely (dashed line); crosses mark the sets never drawn by the structural rules. (b) Proportion of maximum sets never drawn in each of the 24 families tested; grey lines join the two methods.

The sample check flagged all the 150 planted duplicates and 149 of the 150 contaminated samples. It also flagged four samples of the population cohorts for their many relatives, and pairs of close relatives above the duplicate cut-off, which need no action.

On one core of a compute node, a uniform selection took 22 minutes from a population cohort of one million samples, with at most 2 GB of memory, about 12 minutes from a family study of 100,000 samples, and 26 to 52 seconds from an isolate of 4,000 samples whose largest third-degree family had 3,887 members (Supplementary Section S6).

### 3.2. Application to a cohort from genetic isolates

We applied RedKinNet to the cohort of the Italian Network of Genetic Isolates in Friuli Venezia Giulia (INGI-FVG): 1,927 samples from six villages of north-eastern Italy that are geographically isolated and genetically differentiated from each other (Esko et al., 2013), and in some of which consanguineous marriages have been frequent (Cocca et al., 2020). Kinship was estimated with KING-robust from 79,288 single-nucleotide polymorphisms shared by three genotyping arrays (Supplementary Section S7).

At the third-degree threshold, `rkn_check_samples()` flagged four samples as possibly contaminated. They had the four highest heterozygosity rates of the cohort (0.53 to 0.66, against a median of 0.37 on the same array), an independent sign of contamination, since a mixture of two DNAs appears heterozygous wherever the genotypes differ (Anderson et al., 2010). A filter on heterozygosity would also have removed them, but the data had been delivered without sample exclusions, the situation the check is meant for. With these samples, 1,923 of the 1,927, the four included, formed a single third-degree family; without them, the largest family had 500 members. They were excluded from all the analyses that follow; 24 pairs of probable duplicates were kept, since at most one of each pair is selected (Supplementary Section S7).

Table 2 summarises the networks of the remaining 1,923 samples. The largest family grows from 31 members at the first degree to 500 at the third, and the largest width is 19, so that the engine resolves every family exactly. RedKinNet always reached the maximum size computed by integer programming, in at most 4 seconds with the inclusion probabilities, whereas PLINK 2, KDPS and NAToRA retained up to 8, 19 and 12 fewer, in at most 11 seconds. plinkQC reached the maximum size at the first degree, but exhausted 16 GB of memory at the second and did not finish within 6 hours at the third: through igraph, it enumerates all the maximal sets of each family, more numerous than the maximum sets, which number about 4 × 10^7^ and 10^28^ in the largest second- and third-degree families.

**Table 2.** Kinship networks of the INGI-FVG cohort (1,923 samples, without the four flagged). Families: of at least two members; Related: samples with a relative; *w*: largest width; *N* (*G*): number of maximum sets; Maximum size: RedKinNet, equal to the integer-programming optimum; PLINK 2, KDPS, NAToRA: their sizes, over ten orders of ties for KDPS; *E*|*S*_1_ \ *S*_2_|: expected number of members of a uniform draw not in another.

| Threshold | Families | Related | Largest | *w* | log<sub>10</sub> *N*(*G*) | Maximum size | PLINK 2 | KDPS | NAToRA | *E*\|*S*<sub>1</sub> \ *S*<sub>2</sub>\| |
|---|---|---|---|---|---|---|---|---|---|---|
| First degree | 328 | 1,419 | 31 | 7 | 127.3 | 1,155 | 1,154 | 1,147–1,150 | 1,155 | 205.0 |
| Second degree | 210 | 1,528 | 81 | 8 | 124.5 | 973 | 965 | 959–963 | 964 | 195.0 |
| Third degree | 92 | 1,630 | 500 | 19 | 102.5 | 846 | 839 | 827–832 | 834 | 162.3 |

The networks have 10^102^ to 10^127^ maximum sets, all equally large; two uniform selections differ on average in about a fifth of their members, and 913, 975 and 846 samples have an inclusion probability strictly between 0 and 1. Across 1,000 uniform draws at the third degree (Supplementary Figure S5), the selection contained between 352 and 435 pairs related at the fourth degree, the proportion of women ranged from 0.515 to 0.559 and the mean age from 51.2 to 52.7 years, always below and above those of the cohort (0.5648 and 49.71 years), as at the other thresholds. Selections by the structural rules with different seeds varied just as much, with 342 to 438 fourth-degree pairs: choosing a selection by a rule does not remove this variation but leaves its distribution unspecified.

Among the maximum sets, the proportion of women ranges from 0.43 to 0.63 at the second degree and from 0.44 to 0.63 at the third, and the mean age from 48.3 to 56.4 and from 48.8 to 55.4 years (Supplementary Figure S4). At both degrees `rkn_select_global()` reached every target considered without giving up any individual: half women, the proportion of women in the cohort to within 2 × 10^−5^, and mean ages of 50 years and of the cohort. At the third degree three to five families exceeded the budget of the composition tables, so the compositions, although on target, may not be the closest possible. Preferring call rates above 0.99 halved the selected samples with a lower call rate, from medians of 10 and 9 across uniform draws to 5 and 4 at the second and third degrees, at the same size.

## 4. Discussion

Selecting unrelated individuals is a routine step of genetic analyses, usually delegated to a single command whose result is taken as given. RedKinNet makes it exact and explicit: the selection is as large as possible, also in genetic isolates; its arbitrariness is quantified within the limits of the engine, which the real cohort met; and its composition is brought as close as possible to a target.

Even sparse cohorts have an astronomical number of maximum sets, and the individuals that differ between two of them are not a negligible minority; any statistic computed on the selection inherits this variation (Supplementary Section S7). In the real cohort at the third degree, under the kinship model, an allele frequency varies across uniform draws with a standard deviation of a third of its standard error, less than membership suggests, since exchanged individuals are related to their replacements. A test of association gains little from this relatedness: its null *z* statistic varies with a standard deviation of 0.44, moving a *p*-value at the genome-wide significance level of 5 × 10^−8^ between 4 × 10^−9^ and 5 × 10^−7^. We suggest reporting, with every selection, the seed, the number of maximum sets and the expected difference between two uniform draws, and repeating the analysis over several uniform draws whenever a conclusion lies near a significance threshold. Uniform draws make this sensitivity analysis well defined; greedy tools and structural rules never reach some maximum sets.

Criteria within each family are also offered by PRIMUS and plinkQC, and PedMine, designed for population isolates, selects a subset of given size with minimal kinship, optionally with fixed numbers of men and women (Douglas and Sandefur, 2008); to our knowledge, RedKinNet is the first tool to bring the composition of a maximum set as close as possible to a target.

The method has limitations. Some families can exceed the limits of the exact engine: this happened in the synthetic isolates at the third degree, and in the real cohort only with its cut-off lowered by 0.005 (Supplementary Table S3). In these families RedKinNet still selects a maximum set, but neither uniformly nor with counts or exact inclusion probabilities, and the composition may not be the closest to the target; such families are reported. A family that exceeds the limits even after the reduction stops the selection with an error. A composition target concerns one covariate at a time, rounded to a grid if numeric. The selection depends on the threshold and on the kinship estimates: estimation noise near a cut-off changes the network, and uniformity refers to the maximum sets of the estimated network. When only related pairs are listed, the contamination check counts relatives alone and can flag members of large pedigrees.

These limitations suggest extensions: joint targets on several covariates; propagating the uncertainty of the kinship estimates into the selection; and, for the contamination check, the structure of the network around each sample, since the relatives of a contaminated sample, unlike those of a member of a large pedigree, are seldom related to each other (Akoglu et al., 2015). Integer programming, which finds the maximum size but neither counts the maximum sets nor draws among them uniformly, could resolve the families beyond the limits of the engine, keeping the closest composition but not uniformity. Finally, maximum sets differ in the relatedness left among their members below the threshold; minimising it, or maximising an effective sample size, depends on the kinship of every selected pair rather than on totals over families, and calls for different algorithms.

## 5. Conflicts of interest

The authors declare that they have no competing interests.

## 6. Funding

This work was supported by the Italian Ministry of Health, through the contribution given to the Institute for Maternal and Child Health IRCCS Burlo Garofolo, Trieste, Italy.

## 7. Data availability

RedKinNet is available from CRAN at https://CRAN.R-project. org/package=RedKinNet and at https://github.com/PaoloDalena/ RedKinNet; the version described here, 0.1.0, is archived at https://doi.org/10.5281/zenodo.24499856. The scripts that reproduce the analyses of synthetic data and the figures are at https://github. com/PaoloDalena/RedKinNet-paper, archived at https://doi.org/10.5281/zenodo.25391937. The INGI-FVG cohort is described by Cocca et al. (2020); the study was approved by the Ethics Committee of the IRCCS Burlo Garofolo, and all participants gave written informed consent. The kinship estimates and covariates analysed here cannot be shared publicly to protect the privacy of the participants; they are available from the corresponding author on reasonable request, subject to approval by the IRCCS Burlo Garofolo.

## 8. Acknowledgments

## Supplementary material

### S1. Genetic background

This section summarises, for readers outside genetics, the notions on which the method rests, beyond those introduced in the main text.

#### Kinship

Two copies of a DNA segment are *identical by descent* (IBD) when they were inherited from a common ancestor. The kinship coefficient *ϕ_ij_* of individuals *i* and *j* is the probability that an allele drawn at random from *i* and one drawn at random from *j*, at the same position, are IBD. For relatives of degree *d* in a population without inbreeding, its expected value is 2^−(*d*+1)^: 1*/*4 for parent and offspring or full siblings, 1*/*8 for grandparent and grandchild, half siblings, or uncle or aunt and nephew or niece, and 1*/*16 for first cousins. The kinship of an individual with itself is (1 + *F_i_*)*/*2, where *F_i_* is its inbreeding coefficient, and equals 1*/*2 without inbreeding; a sample genotyped twice, or a pair of monozygotic twins, therefore has a kinship of about 1*/*2. Twice the kinship is the proportion of the genome that two non-inbred individuals share IBD, the quantity estimated by the `PI_HAT` statistic of PLINK 1.9 (Purcell et al., 2007; Chang et al., 2015): a parent and its child have `PI_HAT` = 1*/*2 and a kinship of 1*/*4.

#### Estimation

Classical moment estimators, such as that of PLINK 1.9, compare the genotypes of a pair with allele frequencies estimated from the whole sample, and thereby assume a homogeneous population; under population structure they systematically inflate the relatedness of individuals from the same subpopulation (Manichaikul et al., 2010). The KING-robust estimator relies on the genotypes of the pair and remains valid in structured populations; it is implemented in KING and in PLINK 2 (`--make-king`). Its estimates are close to zero for unrelated pairs, and strongly negative values indicate individuals drawn from distinct populations (Manichaikul et al., 2010). Degrees are inferred by comparing the estimate with cut-offs at the geometric midpoints between the expected values of adjacent degrees, 2^−(*d*+3*/*2)^ (Table S1 and Figure S1); with genome-wide genotypes the inference is reliable up to the third degree (Manichaikul et al., 2010).

**Table S1.** Expected kinship coefficient by degree of relationship and cut-offs used by KING to infer the degree (Manichaikul et al., 2010). Pairs below the third-degree cut-off are treated as unrelated.

| Relationship | Examples | Expected kinship | Inferred when kinship lies in |
|---|---|---|---|
| Duplicate | same individual, monozygotic twins | 1/2 | above 0.354 |
| First degree | parent and offspring, full siblings | 1/4 | [0.177, 0.354] |
| Second degree | half siblings, grandparent and grandchild | 1/8 | [0.0884, 0.177] |
| Third degree | first cousins | 1/16 | [0.0442, 0.0884] |

**Figure S1.**
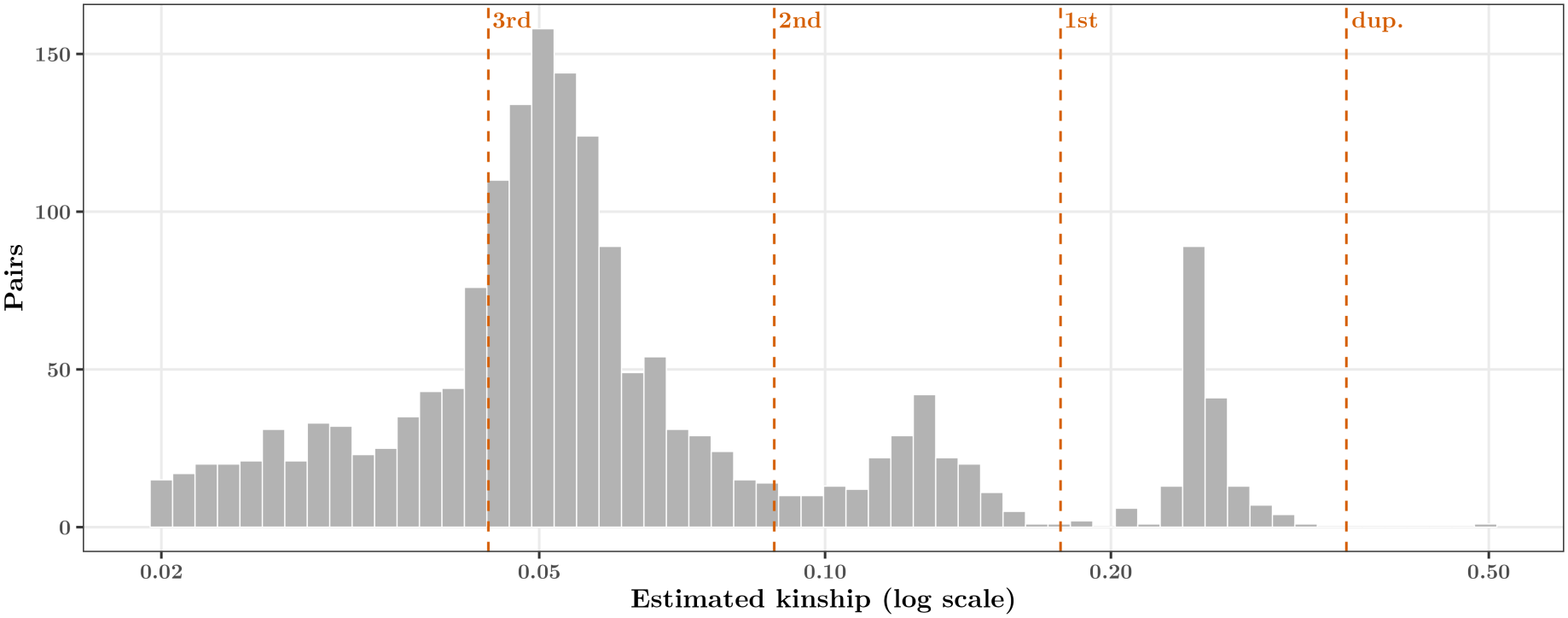
Distribution of the estimated kinship of the pairs listed in the example data of the package (752 synthetic samples; logarithmic scale), with the KING cut-offs of Table S1.

#### Why related individuals are excluded

Three points complete the main text. First, the inflation of false positive associations by relatedness unknown to the investigator, called *cryptic relatedness*, is usually negligible in well-designed case-control studies of outbred populations, but it can be serious when the sampling favours relatives and in founder populations (Voight and Pritchard, 2005). Second, principal component analysis is used both to describe genetic ancestry and to correct association studies for it (Price et al., 2006); in related samples, a subset of unrelated individuals can serve as the reference on which the components are computed (Conomos et al., 2015), so that the subset is used even when the analysis includes everyone. Third, when a related pair must be split, a common practice keeps the member with the better genotype quality, for instance the higher call rate (Anderson et al., 2010), a preference that the criteria of RedKinNet express.

#### Genetic isolates

The members of a genetic isolate are related to each other through many lines of descent, and consanguineous marriages may be frequent; the villages of the Italian Network of Genetic Isolates in Friuli Venezia Giulia are examples (Cocca et al., 2020). In such populations a kinship network contains large families whose members are connected by many cycles, the structures that make the selection most demanding.

#### Sample problems visible in kinship

A sample contaminated with DNA from another individual is genotyped as a mixture: positions where the two individuals differ tend to be called heterozygous, and an excessive heterozygosity rate is a standard indication of contamination in quality control (Anderson et al., 2010). Dedicated methods estimate the proportion of contaminating DNA from sequencing reads or array data (Jun et al., 2012). The mixture also shares alleles with many members of the cohort, so that the sample appears weakly related to a large part of it and, in a kinship network, becomes a hub that joins families otherwise unrelated.

### S2. Sample checks

The check of `rkn_check_samples()` describes each sample *i* by the number *r_i_* of samples related to it at the threshold and by its mean kinship 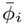 with the samples it is not related to, that is, over the pairs below the third-degree cut-off. Leaving the relatives out of the mean prevents a sample with many true relatives, or a member of a small cohort with one close relative, from looking contaminated. Both features are standardised robustly (Hampel, 1974; Leys et al., 2013),

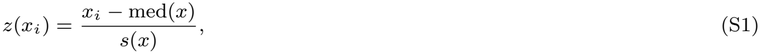

where med(*x*) is the median of the feature over the *n* samples and *s*(*x*) a robust estimate of its scale. By default, *s*(*x*) is the median absolute deviation (MAD) from the median, 1.4826 med*_j_* |*x_j_* − med(*x*)|, where the constant makes it consistent with the standard deviation under normality. When the MAD is zero, as for the number of relatives in a cohort where most samples have none, *s*(*x*) is the mean absolute deviation from the median, *n*^−1^ ∑*_j_* |*x_j_* −med(*x*)|, multiplied by 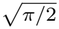, which makes it consistent with the standard deviation under normality as well.

A sample is flagged as possibly contaminated when 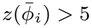 and *z*{log(1 + *r_i_*)}*>* 3, and as possibly of different ancestry when 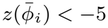; the latter samples have no relatives and change neither the network nor the selection, so this flag is informative only. When the input lists only related pairs, the mean kinship cannot be computed and contamination is judged on *z*{log(1 + *r_i_*)}*>* 5 alone. Pairs with kinship above the duplicate cut-off are flagged as possible duplicates or monozygotic twins; the selection keeps at most one member of such a pair by construction, but the pair deserves a quality check. For each sample flagged as possibly contaminated, the check reports the size of the largest family without it, and without all the flagged samples together, since several contaminated samples related to the same individuals hold the families together jointly. The network is built with the check enabled by default, which warns about duplicates and possible contamination, and the flagged samples are excluded on request.

### S3. Structural rules and exact engine

#### S3.1. Structural rules

With `rkn_select_random(uniform = FALSE)`, each family is resolved by structural rules, which keep or discard outright the members that the maximum sets they consider all keep or all discard, and choose at random among the others. Families of up to five members are matched against a curated list of 30 rules that together cover every connected graph with at most five vertices (one, one, two, six and twenty-one graphs with one to five vertices); one rule covers two graphs with five vertices and the same degrees, which it resolves by enumeration. Each rule lists the members to keep and those to discard, and groups the remaining members into alternatives among which one is chosen at random.

In larger families, some simple structures are recognised first: a star is resolved by keeping its leaves; a path with an odd number of members by keeping alternate members from one end; and a path or a cycle with an even number of members by choosing at random between its two sets of alternate members. In any other family, the following rules are applied repeatedly until none applies: an undecided member with no undecided relatives is kept; a member with a single undecided relative (a leaf) is kept and that relative discarded; the relatives of the kept members are discarded. The members still undecided are matched again against simple structures (a star; a clique, of which one member is kept at random; a path; a cycle) and are otherwise resolved by drawing a maximum set of the graph they induce with the exact engine, which also resolves the cycles with an odd number of members; when this graph exceeds the limits of the engine, it is first reduced by dominance (Section S3.3).

Every rule preserves the largest attainable size, so the result is always a maximum set, and each decision comes with a reason, which the diagnostics report. By fixing choices that some maximum sets make differently, however, the rules make those sets unreachable (Figure S2).

**Figure S2.**
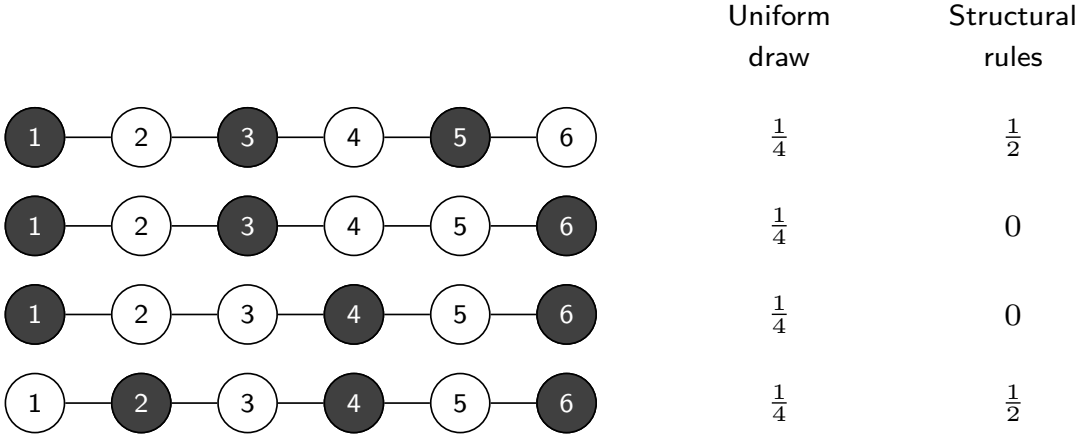
The four maximum sets of a family of six relatives forming a path, in which each member is related only to the previous and to the next one; filled circles mark the selected members, and the two columns give the probability with which each maximum set is selected by the uniform draw and by the structural rules. The rule for paths with an even number of members chooses at random between the two sets of alternate members (first and last row), so that the other two maximum sets are never selected. Accordingly, the uniform draw selects members 1 and 6 with probability 3*/*4, members 2 and 5 with probability 1*/*4 and members 3 and 4 with probability 1*/*2, whereas the structural rules select every member with probability 1*/*2.

#### S3.2. Elimination ordering and messages

Eliminating a member removes it from the graph and joins its remaining relatives into a clique. The order is chosen greedily: at each step, the member whose remaining relatives need the fewest new edges to form a clique (min-fill, with ties broken by the fewest remaining relatives) or, in families of more than 1,000 members, where computing the fill at every step is slow, the member with the fewest remaining relatives (min-degree). The remaining relatives of *v* when it is eliminated form its scope *∂v*, and the width of the ordering, *w* = max*_v_* |*∂v*|, is an upper bound on the treewidth of the family. Other ordering heuristics and further reduction rules were not explored; they could extend the families computed exactly.

Eliminating *v* produces, for every assignment *x_∂v_* of its scope, a message *µ_v_*(*x_∂v_*) = (*s, c*): the largest weight *s* attainable by *v* and by the members eliminated before it whose messages reached *v*, directly or through other members, given *x_∂v_*, and the number *c* of their assignments that attain it. For *b* ∈ {0, 1}, (*s_b_, c_b_*) combines the messages received by *v* under *x_v_* = *b*, weights adding and counts multiplying, with *w_v_* added to *s*_1_, and with (*s*_1_*, c*_1_) = (−∞, 0) when *x_v_* = 1 would select *v* together with a relative selected in the scope; the message is then given by (1) and sent to the member of *∂v* that is eliminated first. The last member of the family has an empty scope, and its result gives the largest weight, *α*(*F*) with unit weights, and the number of selections that attain it, *N* (*F*). A family is attempted when its width is at most 20, which keeps the largest table at about two million entries, or when its tables hold at most 2^25^ entries in all, as in families that exceed width 20 at only a few steps of the ordering. Counts are held in double precision, rescaled when they exceed 10^100^ and accumulated on the logarithmic scale, so that counts beyond 2^53^, and the probabilities derived from them, are exact up to rounding error.

##### Inclusion probabilities

The probabilities (3) are computed by a second pass in reverse elimination order, which returns to each member the information gathered from the members eliminated after it. Every entry of a message is finite and attained by at least one assignment, since leaving all members out is always possible, so that a message can be divided out of a table.

#### S3.3. Reduction by dominance

The largest families of genetic isolates can exceed both limits of the engine. A member *v* is *dominated* by a relative *u* when every relative of *u* is also a relative of *v*, that is, when the closed neighbourhoods satisfy *N* [*u*] ⊆ *N* [*v*]; with weights, *u* must also weigh at least as much as *v*. Exchanging *v* for *u* in a selection that contains *v* gives another selection of the same size and no smaller weight, so removing a dominated member leaves the largest size and weight unchanged, a reduction rule of exact algorithms for maximum independent sets (Fomin et al., 2009). All dominated members are removed at once, keeping one member among those with identical closed neighbourhoods and weights, which also preserves the largest size and weight (Proposition S1), and the reduction is repeated until no member is dominated. The reduction does not preserve the set of maximum sets, since a maximum set may contain a dominated member; it is therefore used only to find one maximum set when a family exceeds the limits of the engine. The leaf rule of the structural rules is its special case in which *u* is a leaf. If a family, or the part of it left undecided by the structural rules, still exceeds the limits after the reduction, the selection stops with an error that names one of its members and suggests excluding the samples flagged by the check or using a threshold that joins closer relatives only.

Throughout, *G* = (*V, E*) is a graph, *N* (*v*) the set of neighbours of *v* and *N* [*v*] = *N* (*v*) ∪ {*v*}its closed neighbourhood; *w_v_* ≥ 0 is the weight of *v*, and the weight of a set is the sum of the weights of its members.

##### Proposition S1

Let *u* and *v* be adjacent vertices with *N* [*u*] ⊆ *N* [*v*] and *w_u_* ≥ *w_v_*. Then some independent set of maximum weight does not contain *v*; with unit weights, *α*(*G* − *v*) = *α*(*G*). More generally, let *D* be a set of vertices such that each *v* ∈ *D* has a neighbour *d*(*v*) ∉ *D* with *N* [*d*(*v*)] ⊆ *N* [*v*] and *w*_*d*(*v*)_ ≥ *w_v_*. Then some independent set of maximum weight avoids *D*.

*Proof* Let *S* be an independent set of maximum weight and *D_S_* = *S* ∩ *D*. Consider *S*^′^ = (*S* \ *D_S_*) ∪ {*d*(*v*) : *v* ∈ *D_S_*}. Since each *d*(*v*) weighs at least as much as *v*, it suffices to show that *S*^′^ is independent and that the map *v* ↦ *d*(*v*) is injective on *D_S_*; then *S*^′^ has weight at least that of *S*, hence maximum weight, and avoids *D*.

Let *v* ∈ *D_S_* and *x* ∈ *S, x* ≠ *v*. Since *S* is independent, *x* ∉ *N* [*v*], hence *x* ∉ *N* [*d*(*v*)]: *d*(*v*) is neither equal nor adjacent to any other member of *S*. In particular *d*(*v*) ∉ *S* \ *D_S_*, and *d*(*v*) is not adjacent to any member of *S* \ *D_S_*. Let now *v, v*^′^ ∈ *D_S_* be distinct. If *d*(*v*) = *d*(*v*^′^), then *v*^′^ ∈ *N* [*d*(*v*)] ⊆ *N* [*v*], so *v*^′^ would be equal or adjacent to *v*, which contradicts the independence of *S*. If *d*(*v*) and *d*(*v*^′^) were adjacent, then *d*(*v*^′^) ∈ *N* [*d*(*v*)] ⊆ *N* [*v*], so *d*(*v*^′^) would be adjacent to *v* (it differs from *v*, being outside *D*), hence *v* ∈ *N* [*d*(*v*^′^)] ⊆ *N* [*v*^′^], again a contradiction. Thus *S*^′^ is independent and the map is injective. The first statement is the case *D* = {*v*}. □

The batch reduction removes every dominated vertex at once, keeping, among vertices with identical closed neighbourhoods and weights, the one with the smallest index. Domination with this tie-breaking is a strict partial order, so every removed vertex is dominated by a vertex that is kept (a minimal element below it, which is adjacent to it since it lies in its closed neighbourhood), and Proposition S1 applies to the set of removed vertices. Repeating the reduction preserves the maximum weight at each round, by induction.

#### S3.4. Variable elimination on a small family

Consider a family of four members *a, b, c* and *d*, in which *a* is related to *b, b* to *c* and *c* to *d*, with unit weights. Its maximum sets are {*a, c*}, {*a, d*}and {*b, d*}, so that *α*(*F*) = 2 and *N* (*F*) = 3. At each step the min-fill ordering eliminates a member with a single remaining relative, which adds no edge; with the order *a, b, c, d* the scopes are *∂a* = {*b*}, *∂b* = {*c*}, *∂c* = {*d*}and *∂d* = ∅, and the width is 1.

Table S2 lists the messages. When *a* is eliminated it has received no message: if *b* is left out, *a* can be selected, and the largest weight is 1, attained in one way; if *b* is selected, *a* must be left out, and the largest weight is 0. When *b* is eliminated, it combines this message with its own choice: if *c* is left out, selecting *b* (weight 0 + 1) and leaving it out (weight 1, with *a* selected) both reach weight 1, so the message records weight 1 attained in two ways, {*a*}and {*b*}. Proceeding in the same way, the last member, *d*, finds the largest weight 2 under both of its values, attained in one way when *d* is left out ({*a, c*}) and in two ways when it is selected ({*a, d*}and {*b, d*}), hence *N* (*F*) = 1 + 2 = 3.

The uniform draw visits the members in the reverse order. By (2), *d* is selected with probability 2*/*3. If *d* is selected, *c* must be left out, and *b* is then selected with probability 1*/*2, since both of its values attain weight 1 when *c* is left out, each in one way; *a* is selected whenever *b* is not. If *d* is left out, only the selection of *c* attains the largest weight, which forces *a* in and *b* out. Each maximum set is therefore drawn with probability 1*/*3, and the inclusion probabilities are *π_a_* = *π_d_* = 2*/*3 and *π_b_* = *π_c_* = 1*/*3.

**Table S2.**
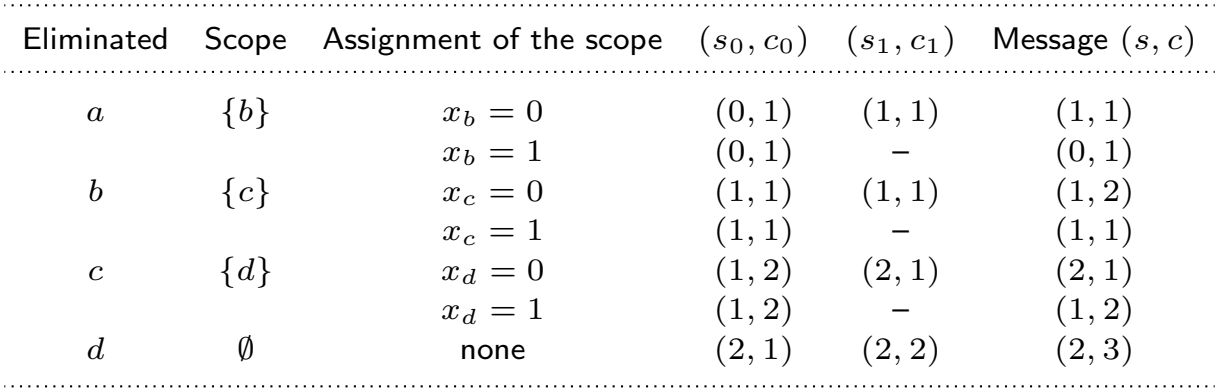
Messages of the elimination of the family *a*–*b*–*c*–*d* in the order *a, b, c, d*, with unit weights. For each assignment of the scope, (*s*_0_*, c*_0_) and (*s*_1_*, c*_1_) are the largest weight and its number of selections with the eliminated member left out and selected, and the message is the pair (*s, c*) of (1); a dash marks a selection excluded because a relative in the scope is selected.

| Eliminated | Scope | Assignment of the scope | (*s*<sub>0</sub>, *c*<sub>0</sub>) | (*s*<sub>1</sub>, *c*<sub>1</sub>) | Message (*s*, *c*) |
|---|---|---|---|---|---|
| *a* | {*b*} | *x*<sub>*b*</sub> = 0 | (0, 1) | (1, 1) | (1, 1) |
|  |  | *x*<sub>*b*</sub> = 1 | (0, 1) | – | (0, 1) |
| *b* | {*c*} | *x*<sub>*c*</sub> = 0 | (1, 1) | (1, 1) | (1, 2) |
|  |  | *x*<sub>*c*</sub> = 1 | (1, 1) | – | (1, 1) |
| *c* | {*d*} | *x*<sub>*d*</sub> = 0 | (1, 2) | (2, 1) | (2, 1) |
|  |  | *x*<sub>*d*</sub> = 1 | (1, 2) | – | (1, 2) |
| *d* | ∅ | none | (2, 1) | (2, 2) | (2, 3) |

### S4. Criteria and composition targets

#### Criteria

`rkn_criterion_cutoff()` prefers individuals whose value of a numeric covariate lies above, or below, a cut-off, and `rkn_criterion_level()` prefers individuals with a given value of a covariate. For a disease with late onset, for example, controls older than the age of onset are more informative than younger ones, who may still develop it. A criterion scores a selection by the proportion of its members with a known value that satisfy the condition. When no member of the family has a missing value, the selections compared have the same size, so the proportion ranks them as the number of members satisfying the condition does; this number adds up over members and is maximised by the engine itself. With a primary indicator *a_v_* and a secondary indicator *b_v_*, the integer weights

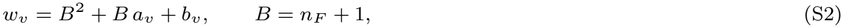

rank the selections by size first, then by the primary and then by the secondary criterion. With missing values the score is no longer additive, and the criteria are evaluated on candidate sets: all the maximum sets when there are at most 10,000, otherwise 10,000 uniform draws.

#### Objective

For a selection *S*, let *J* = *α*(*G_t_*) − |*S*|, let *C* be the number of selected individuals in the category of interest or, for a numeric covariate, the sum of their values on an integer grid, and let *M* be the number of selected individuals with a missing value; the composition is computed among the |*S*| − *M* individuals with a known value. For a target proportion *p*, or a target mean *µ*, the distance of *S* from the target is

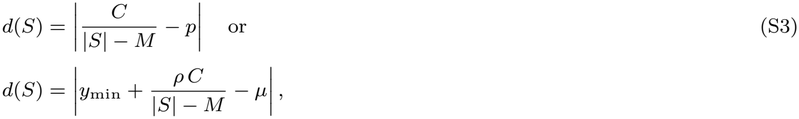

where *y*_min_ is the smallest value of the covariate and *ρ* the resolution of the grid.

#### Family profiles

For each family *F* and each *j* ≤ min(*L, n_F_*), the engine counts the unrelated subsets of size *α*(*F*) − *j* by their totals (*c, m*), giving the profile *N_F_* (*j, c, m*). The tables of the messages are indexed by the assignment of the scope, by *j* and by the value total: combining two tables becomes a convolution over sizes and values, truncated at *L*, and partial subsets more than *L* below the largest size attainable with the same assignment are dropped, since no completion of them stays within the loss allowed. The two totals are encoded as one value, *c* + (*n_c_* + 1) *m*, where *n_c_* is the total of *c* over the family. A family whose tables would exceed 4 × 10^6^ cells, or 4 × 10^9^ operations, contributes only some of its maximum sets: those with the smallest and the largest totals, found exactly with weights as in (S2), and those of 100 uniform draws. In families too intricate for the weighted engine even after the reduction by dominance with weights, the extremes are sought among the maximum sets that remain after the reduction without weights, and are then approximate. Such a family is reported as inexact: the selection keeps the largest size but may miss the best composition. Samples without relatives are grouped by value, since the members of a group are interchangeable: *t* of the *n* members of a group can be left out in 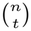 ways.

#### Combination and draw

A first pass computes, for each number of individuals given up, the smallest and largest totals attainable by the families combined so far, and each table of (5) covers exactly these ranges; families with missing values, which enlarge the third dimension, are combined last. Keeping the counts on the logarithmic scale preserves rare combinations, such as those that attain an extreme target. Only the tables after every 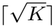-th family are stored, where *K* is the number of families, and the others are recomputed when going back, so that memory grows with the square root of the number of families. Memory and work are estimated before any table is allocated: beyond 10^8^ cells, about 800 MB, the selection stops with an error, and beyond 1.5 × 10^9^ cell operations, about half a minute on a laptop, a message warns that it may take several minutes. The best totals are drawn in proportion to their number of selections; going back through the families, the option of each family is drawn in proportion to the number of selections of the preceding families that complete it, and within each family a subset with the chosen totals is drawn uniformly from its profile. The selection is therefore uniform among those that attain the best composition at the largest size whenever every family is exact.

#### Numeric covariates

For the search only, the values *y_v_* are rounded to integer steps round{(*y_v_* − *y*_min_)*/ρ*}. By default *ρ* = 1 for integer values spanning at most 100 units, such as ages in whole years; otherwise *ρ* is the smallest of 1, 2 or 5 times a power of 10 that divides the range into at most 100 steps. Rounding moves the mean of any selection by at most *ρ/*2; since the selection minimises the distance of the rounded mean, the distance of its recorded mean from the target exceeds the smallest attainable by at most *ρ*. When the default grid would make the tables exceed the memory budget, or the work exceed about five minutes on a laptop, as for ages in years in cohorts of about a million samples, *ρ* is coarsened along the same sequence until they fit. A coarse grid moves the selected mean only slightly: with ages rounded to 10 years, in a synthetic population cohort of 100,000 samples, the selected mean age was 50.07 for a target of 50. The mean reported is that of the recorded values.

#### Trade-off table

By default `rkn_tradeoff()` computes the range for *J* = 0, then for *J* = 1, 2, 4*, …*, doubling until the target falls within the range, at most up to 5% of *α*(*G_t_*), or until the next step would exceed the memory or work budget of the dynamic programme.

## S5. Simulation design and checks

### Population cohort and family study

Independent pedigrees were simulated from a founder couple over three further generations: each couple had a Poisson number of children with mean 2.2, and each child of the second and third generations married, with probability 0.85, an unrelated spouse who entered the pedigree as a founder. In the population cohort, members of the second to fourth generations were sampled independently with probability 0.05, and pedigrees were added until the cohort reached 5,000 samples: most sampled individuals have no relative in the cohort, and the families are small. In the family study, the same pedigrees were sampled with probability 0.7 until the cohort reached 2,000 samples, which gives families of tens of members, as in studies that recruit relatives on purpose.

#### Genetic isolate

A closed population of 2,400 individuals per generation, divided into six villages, was simulated for ten generations. In each generation every individual moved to a random village with probability 0.002; couples were then formed at random within each village; and the children of a generation were assigned to the couples with gamma-distributed weights (shape 2), which makes the family sizes overdispersed, and lived in the village of their mother. The last three generations were sampled with probabilities 0.4, 0.3 and 0.1, from the youngest, which gives 1,920 samples. The kinship accumulated over ten generations of a small population is shared by all members; estimators computed on the sample, such as KING, measure kinship relative to the sample instead. The simulated kinship was therefore expressed relative to the mean kinship 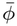 of the sample, as 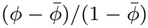, and the estimates were shifted down by 0.025, to reproduce the location of the KING estimates in the INGI-FVG cohort, whose median is −0.021. In a calibration run, the largest first-degree family had 35 members (31 in the real cohort) and the third-degree network split into several large families of up to 715 members (up to 500 in the real cohort), with a larger width than in the real data; the scenario is therefore a demanding test of the exact engine.

#### Estimates, covariates and anomalies

Kinship was computed exactly from the pedigrees by the recursive definition of the kinship coefficient. Estimates added normal noise with standard deviation {(0.15 *ϕ*)^2^ + 0.003^2^}^1*/*2^, which represents both the variation of the realised relatedness around its pedigree expectation and the estimation error; parent and offspring always share exactly half of their genome, so their pairs received the estimation error only. Every sample had a sex, drawn with equal probabilities, an age consistent with its generation and a call rate. In each cohort, five samples were duplicated, with a kinship of about 0.5 with their copy, and five other samples were contaminated, by raising their kinship with every other sample by an amount drawn uniformly between 0.045 and 0.06. Ten cohorts were simulated per scenario, and each was analysed at the first-, second- and third-degree thresholds.

#### Checks

The package includes exhaustive tests: the number of maximum sets, the inclusion probabilities and the distribution of the uniform draws agree exactly with brute-force enumeration on all the 996 non-isomorphic connected graphs with at most seven vertices and on random graphs of up to 14 vertices, and the criteria evaluated over all maximum sets (`optimal = TRUE`) attain the best score found by brute force on all the connected graphs of three to seven vertices, also with missing values. On the synthetic cohorts, every selection was compared with results obtained independently of RedKinNet.

1. *Validity and size.* Every selection was checked to contain no related pair, and its size was compared with the maximum size computed by integer programming, with one constraint for each maximal clique of the network, solved with lp_solve (Berkelaar, 2024).
2. *Counts and inclusion probabilities.* In the families of up to 20 members, all the maximum sets were enumerated with igraph (Csárdi and Nepusz, 2006), and their number and the proportion that contains each member were compared with those computed by the exact engine.
3. *Composition.* The smallest and largest number of women, and the smallest and largest sum of the ages on the grid of the search, among all the maximum sets of the network were computed by integer programming with lexicographic weights, and compared with the range reported by `rkn_tradeoff()`; the composition selected by `rkn_select_global()` was then required to be the closest to the target within that range.
4. *Uniformity.* From each of one additional family study and one additional isolate, the 12 families with the most maximum sets over the three thresholds, among those of 6 to 20 members with 3 to 30 maximum sets, were taken, 24 in all. In each, 2,000 selections were drawn with different seeds, both uniformly and with the structural rules, and the frequencies of the maximum sets were compared with equal frequencies by a chi-square test at the 0.001 level; the *p*-values of the uniform draws were compared with the uniform distribution by a Kolmogorov–Smirnov test.
5. *Sample checks.* The samples flagged by `rkn_check_samples()` were compared with the planted duplicates and contaminated samples. The planted contamination raised the kinship of a sample with every other sample, which is the signal that the check measures; the simulations therefore show that the check detects this signal, not its sensitivity to small fractions of contaminating DNA, which would require mixing genotypes. Pairs of close relatives above the duplicate cut-off were also reported (2, 33 and 116 pairs in the three scenarios, inbreeding raising the kinship in the isolates); they need no action, since the selection keeps at most one member of any related pair.

### S6. Scaling

Run times were measured on one core of an exclusive compute node with an Intel Xeon Gold 6126 processor (2.6 GHz), on synthetic cohorts of the three scenarios of Section S5: population cohorts of 1,000 to 1 million samples, family studies of 1,000 to 100,000 samples and isolates of 1,000 to 4,000 samples, all at the third-degree threshold, with one to five repetitions of each function (Figure S3). Building the network took at most 4 seconds, with 1 million samples.

In population cohorts, whose families are small, the time of the selections without a composition target grew about linearly with the number of samples; that of the composition targets and of the trade-off table grew faster, since both the number of families and the range of the totals grow with the number of samples. With 100,000 samples, the selection by structural rules took about one minute, the uniform selection 1.7 minutes, the selection by criteria one minute (3.3 minutes when evaluated over all maximum sets), the target on the proportion of women 48 seconds and the trade-off table 37 seconds; with 1 million samples, the selections took from 14 minutes (criteria) to 53 minutes (target proportion), and the uniform selection 22 minutes, with at most 2 GB of memory. In family studies, the selection by structural rules took about 6 seconds with 1,000 samples, 24 seconds with 10,000 and 12 minutes with 100,000, and the uniform selection similar times. The time grows faster than the size because a larger study includes more of the rare and intricate families whose exact computation dominates it; the share of the time spent in each part of the computation did not change with the size. In the isolates of 4,000 samples, where a single third-degree family included 3,887 samples, the selections took from 26 to 52 seconds, and the composition targets and the trade-off table about 2 minutes. With ages recorded in years, a target mean age at the default resolution of one year fitted in the memory and time budgets with 100,000 samples, and took 14 minutes in the population cohort; with 1 million samples the default resolution is coarsened automatically to keep the computation within these budgets. On a laptop with an Apple M2 processor the same computations were two to three times faster.

### S7. The INGI-FVG cohort

#### Data

The INGI-FVG cohort comprises individuals from six villages of north-eastern Italy: Clauzetto, Erto, Illegio, Resia, San Martino del Carso and Sauris (Esko et al., 2013; Cocca et al., 2020). The study was approved by the Ethics Committee of the IRCCS Burlo Garofolo, and all participants gave written informed consent (Cocca et al., 2020). The 1,927 samples were genotyped with three arrays. Kinship was estimated from 79,288 autosomal single-nucleotide polymorphisms (SNPs) shared by the three arrays (genome build hg19), selected with PLINK 1.9 (Chang et al., 2015) by removing SNPs with a minor allele frequency below 0.05 or a Hardy–Weinberg equilibrium test *p*-value below 10^−6^, and by pruning for linkage disequilibrium in windows of 50 SNPs, shifted by 5, with an *r*^2^ threshold of 0.2. The estimator was KING-robust, as implemented in PLINK 2 (Manichaikul et al., 2010; Chang et al., 2015). The covariates were sex, age at sampling (from 2 to 91 years), village, genotyping array, and two measures of genotype quality computed with PLINK 1.9: the call rate, one minus the proportion of missing genotypes, and the heterozygosity rate, the proportion of heterozygous genotypes. Sex was missing for 55 samples and age for 63.

#### Sample checks

The four samples flagged as possibly contaminated lay 17 to 31 standard deviations above the mean heterozygosity rate of the other samples genotyped with the same array, and their call rates were at least 0.9995. The check also flagged 25 pairs of possible duplicates, 23 of them genotyped with different arrays, as expected for individuals genotyped twice; one of the two same-array pairs joined two of the four flagged samples. The other 24 pairs were kept, since at most one sample of each pair can be selected. Without the sample of lower call rate of each pair, the maximum sizes were unchanged, and *E*|*S*_1_ \ *S*_2_| fell from 205.0, 195.0 and 162.3 to 199.7, 190.7 and 158.3 at the three thresholds, the samples with an inclusion probability strictly between 0 and 1 from 913, 975 and 846 to 884, 950 and 826, and log_10_ *N* (*G*) by 3.1 to 4.4; the proportion of women in the cohort changed by less than 10^−4^ and its mean age from 49.71 to 49.85 years. The 31 samples flagged as of possibly different ancestry (10 from Resia, 8 from Sauris, 7 from Illegio, 4 from Clauzetto and 2 of unknown village) most likely reflect the differentiation between the villages: the median kinship between members of different villages (−0.024) is lower than within villages (−0.010). In cohorts made of differentiated groups, this flag, which never changes the selection, is therefore of little use. Within villages, pairs genotyped with the same array were related at the third degree more often than pairs genotyped with different arrays (1.8% and 0.7%), in each of the six villages, whereas their median kinship differed by 0.002, and by 0.001 between villages: the difference concerns the related pairs rather than the whole distribution, which points to relatives genotyped together rather than to an artefact of the arrays. The duplicates give a direct test. The 23 pairs genotyped with different arrays had a median kinship of 0.49991 (range 0.440 to 0.49999), against 0.49999 for the one same-array pair without flagged samples, so that the genotypes from different arrays agree. For each of these pairs and each other sample genotyped with the array of one of the two copies, the estimate with the copy on the same array exceeded that with the copy on the other array by 0.0001 on average over all such samples, by 0.0009 (median 0.0000) over the 87 samples related at the third degree to the copy on the same array, 85 of which were also related to the other copy. An attenuation of the estimates between arrays large enough to explain the difference in the proportion of related pairs would have appeared here.

**Figure S3.**
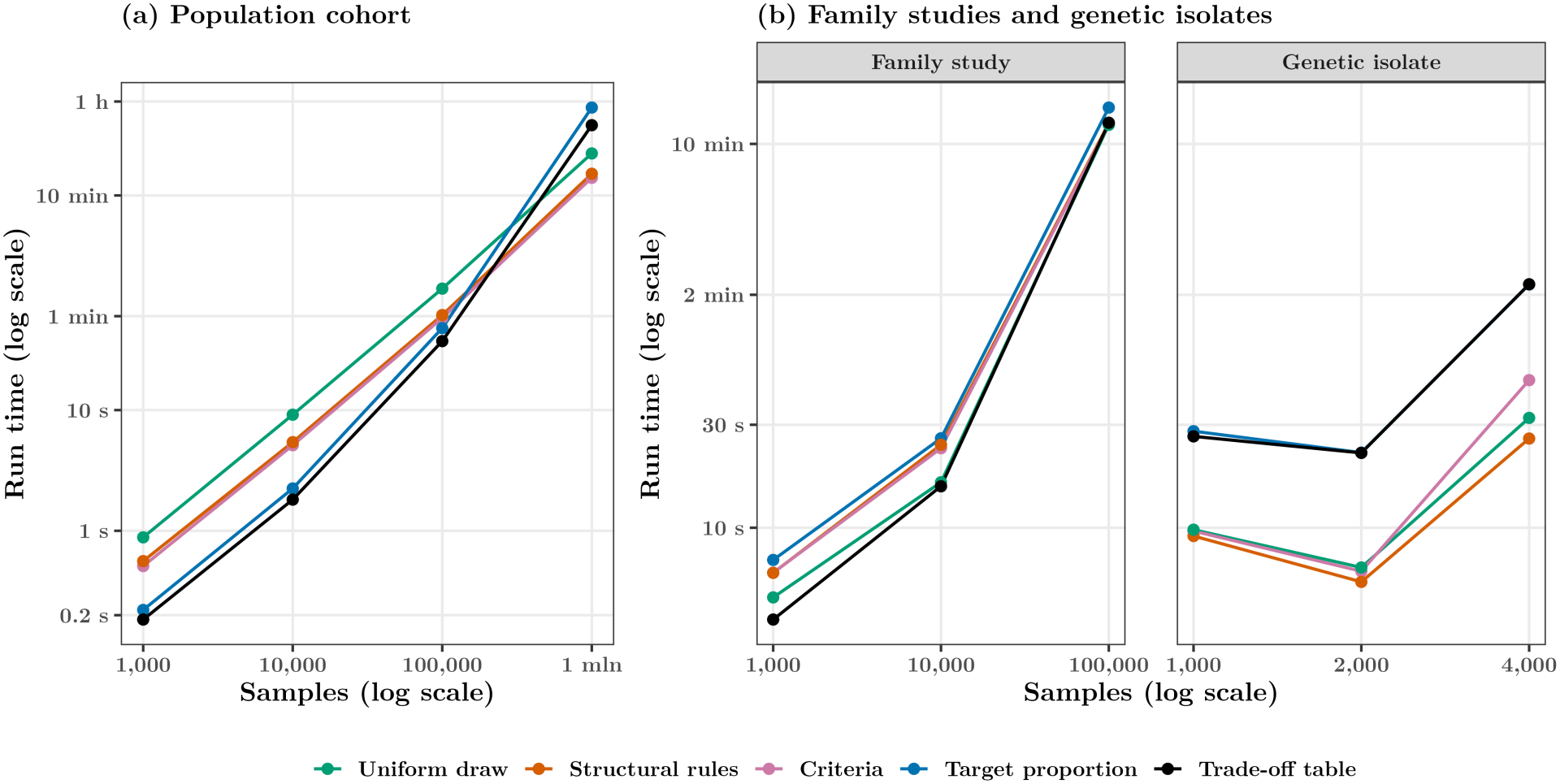
Run time against cohort size on one core of an exclusive compute node (Intel Xeon Gold 6126, 2.6 GHz), at the third-degree threshold; medians of one to five repetitions; both axes on a logarithmic scale. (a) Population cohorts of 1,000 to 1 million samples. (b) Family studies of 1,000 to 100,000 samples and genetic isolates of 1,000 to 4,000 samples. Uniform draw: `rkn_select_random()`; structural rules: `rkn_select_random(uniform = FALSE)`; criteria: `rkn_select_criteria()`, preferring call rates above 0.99; target proportion: `rkn_select_global()`, with half women as the target; trade-off table: `rkn_tradeoff()` for the same target.

#### Comparison with other tools

All tools received the network without the four flagged samples, and none of the selections they returned contained related pairs. PLINK 2 (`--king-cutoff-table`) and plinkQC (`relatednessFilter()`) received the pairs with a kinship of at least 0.02. KDPS 1.0.0 (Gu et al., 2025) removes first the members with most relatives; with a single phenotype value it breaks ties by the order of the identifiers, which we varied by relabelling the samples at random ten times. Its phenotype-naive mode, which breaks ties at random, left related pairs in the selection in our tests and was not used. NAToRA (commit 749b2b0) (Leal et al., 2022) received the cut-off of each threshold with its default tie-break, and chose its exact elimination at the first degree, where the largest family has 31 members, and its heuristic at the others. Each run of KDPS took 5 to 11 seconds, and of NAToRA about 9 seconds, on one core of a compute node (Intel Xeon Gold 6154, 3.0 GHz). On the same nodes, a uniform selection by RedKinNet 0.1.0 with the inclusion probabilities and the diagnostics took 1.1, 0.9 and 3.9 seconds at the three thresholds (medians of five runs), and 0.9, 0.7 and 1.7 seconds without them; integer programming, which gives the maximum size only, took at most 0.1 seconds. KING was not included, since it estimates kinship from the genotypes itself and does not accept other estimates (Staples et al., 2013). PRIMUS resolves the families of more than 60 members whose density is below 15% with an approximation that removes the members with most relatives first (Staples et al., 2013); in this cohort, these are the two largest second-degree families (81 members, densities of 7% and 8%) and six third-degree families of 71 to 500 members (densities of 1% to 9%). The partition of PC-AiR (Conomos et al., 2015) chooses unrelated individuals to represent the ancestries of the sample, not to maximise their number, and was not compared.

#### Sensitivity to the threshold

Estimation noise near a cut-off changes the network. Table S3 gives the third-degree network with the cut-off of 0.0442 lowered and raised by 0.005. The maximum size changed by less than 3%, the largest family kept about 500 members, and two uniform draws still differed in about a fifth of their members; at 0.0392, the expected difference over the families other than the largest was 113.5.

**Table S3.**
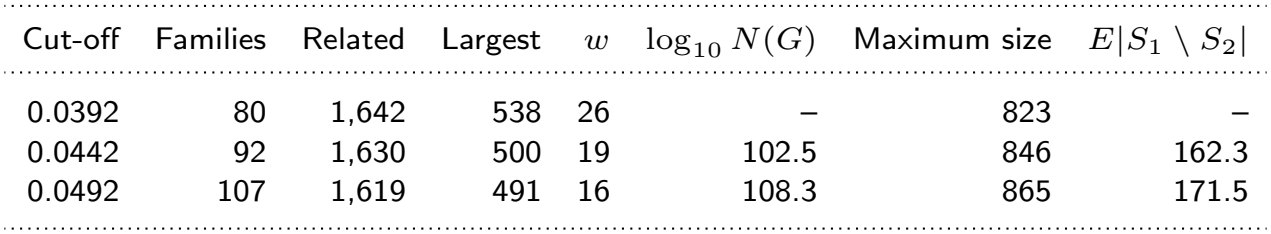
Third-degree network of the INGI-FVG cohort (1,923 samples) with the cut-off lowered and raised by 0.005; columns as in Table 2. Every maximum size equals the optimum of integer programming. At 0.0392 the largest family exceeded the limits of the engine and was resolved by the structural rules, so that its number of maximum sets and the inclusion probabilities of its members are not available, and the draw is not uniform within it.

| Cut-off | Families | Related | Largest | *w* | log<sub>10</sub> *N*(*G*) | Maximum size | *E*\|*S*<sub>1</sub> \ *S*<sub>2</sub>\| |
|---|---|---|---|---|---|---|---|
| 0.0392 | 80 | 1,642 | 538 | 26 | – | 823 | – |
| 0.0442 | 92 | 1,630 | 500 | 19 | 102.5 | 846 | 162.3 |
| 0.0492 | 107 | 1,619 | 491 | 16 | 108.3 | 865 | 171.5 |

#### Composition and variation across selections

Figure S4 shows the compositions reachable at the second and third degrees, and Figure S5 the variation of downstream summaries across 1,000 selections at each threshold. At the first and second degrees the ranges across uniform draws were of the same order as at the third; across 1,000 selections by the structural rules at the third degree, the proportion of women ranged from 0.520 to 0.562 and the mean age from 51.3 to 52.9 years. The evaluation of the call-rate criterion over all maximum sets (`optimal = TRUE`) gave the same numbers as the default.

#### Variation of genetic statistics across draws

Let *S*_1_ and *S*_2_ be two independent uniform draws, of size *α* = *α*(*G_t_*), and 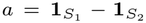. Under the kinship model, the allele counts *g_i_* ∈ {0, 1, 2} at a SNP of allele frequency *p* have covariances 2*p*(1 − *p*) 2Φ*_ij_*, where Φ is the kinship matrix, with diagonal 1*/*2 when inbreeding is ignored (McPeek et al., 2004). The frequencies in the two draws, 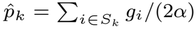, then satisfy 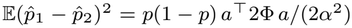, averaged over the genotypes. The variance of 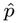 across draws, half the expected squared difference, is therefore *κ* = E(*a*^⊤^2Φ *a*)*/*(2*α*) times the binomial variance *p*(1 − *p*)*/*(2*α*) of *α* unrelated individuals; if the exchanged individuals were unrelated (2Φ = *I*), *κ* would be E|*S*_1_ \ *S*_2_|*/α*. With *x* the indicator of a draw, E(*a*^⊤^2Φ *a*) = 2 ∑*_i,j_* 2Φ*_ij_* Cov(*x_i_, x_j_*), and only pairs within a family contribute, since families are drawn independently. We used the KING estimates for Φ; the covariance of a related pair, never selected together, is −*π_i_π_j_*, and those of the other pairs were estimated from 20,000 draws of each family. At the three thresholds, *κ* was 0.083, 0.104 and 0.112, against 0.178, 0.200 and 0.192 for unrelated exchanges: an allele frequency varies across draws with a standard deviation of 0.29 to 0.34 times its standard error, against 0.42 to 0.45. Setting to zero the median kinship of the pairs of each family not related at the threshold, and removing the probable duplicates, changed *κ* by less than 0.001. For a test of association, let *R* be the correlation matrix of the residuals of the trait. Under the null hypothesis, the *z* statistics of the two draws satisfy approximately E (*z*_1_ − *z*_2_)^2^ = *a*^⊤^(2Φ ○ *R*) *a/α*, as for studies with overlapping subjects (Lin and Sullivan, 2009): a pair of relatives contributes through the product of its genetic and residual correlations, which is small. With uncorrelated residuals, the variance of *z* across draws is E|*S*_1_ \ *S*_2_|*/α*, a standard deviation of 0.42 to 0.45 at the three thresholds.

**Figure S4.**
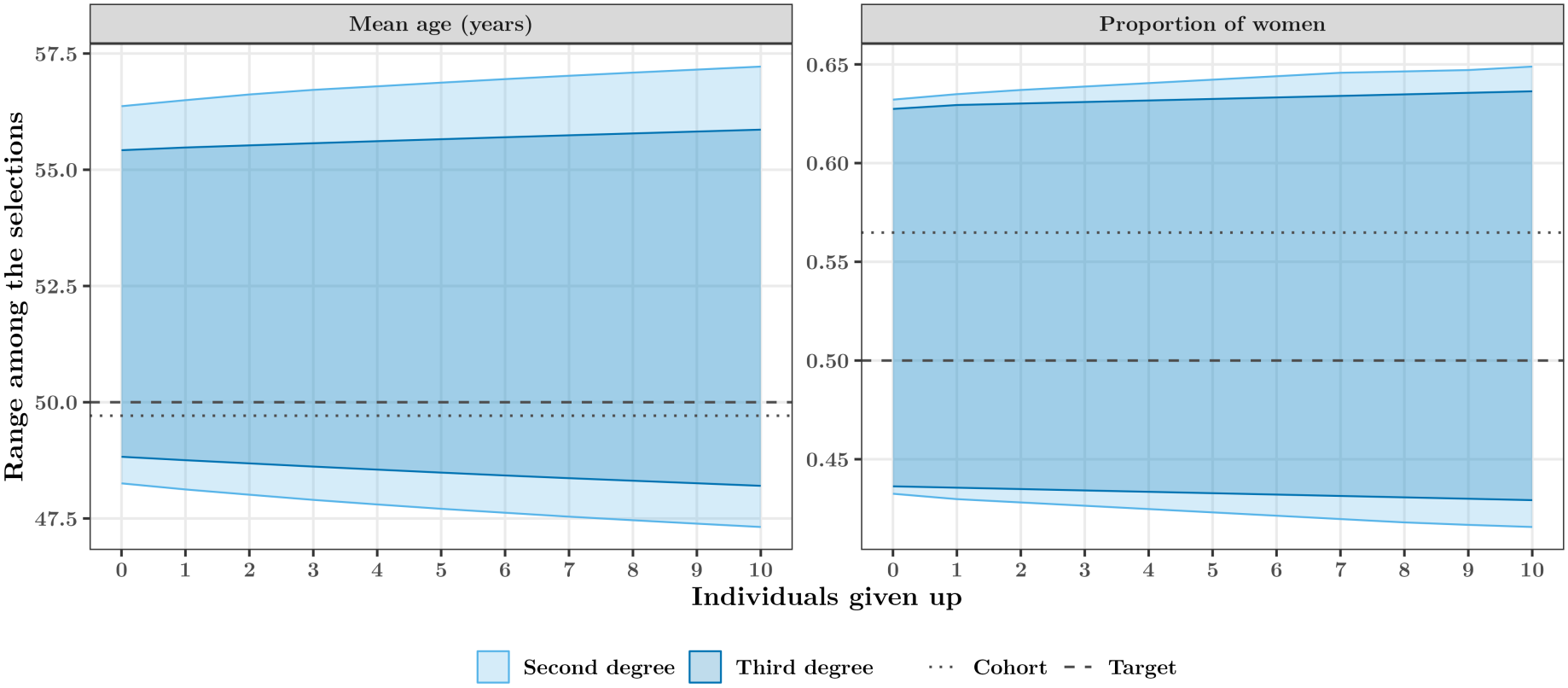
Composition reachable in the INGI-FVG cohort: range of the mean age at sampling (left) and of the proportion of women (right) among the selections that give up at most ten individuals, at the second and third degrees. Dashed lines mark the targets, 50 years and one half; dotted lines the values of the whole cohort.

**Figure S5.**
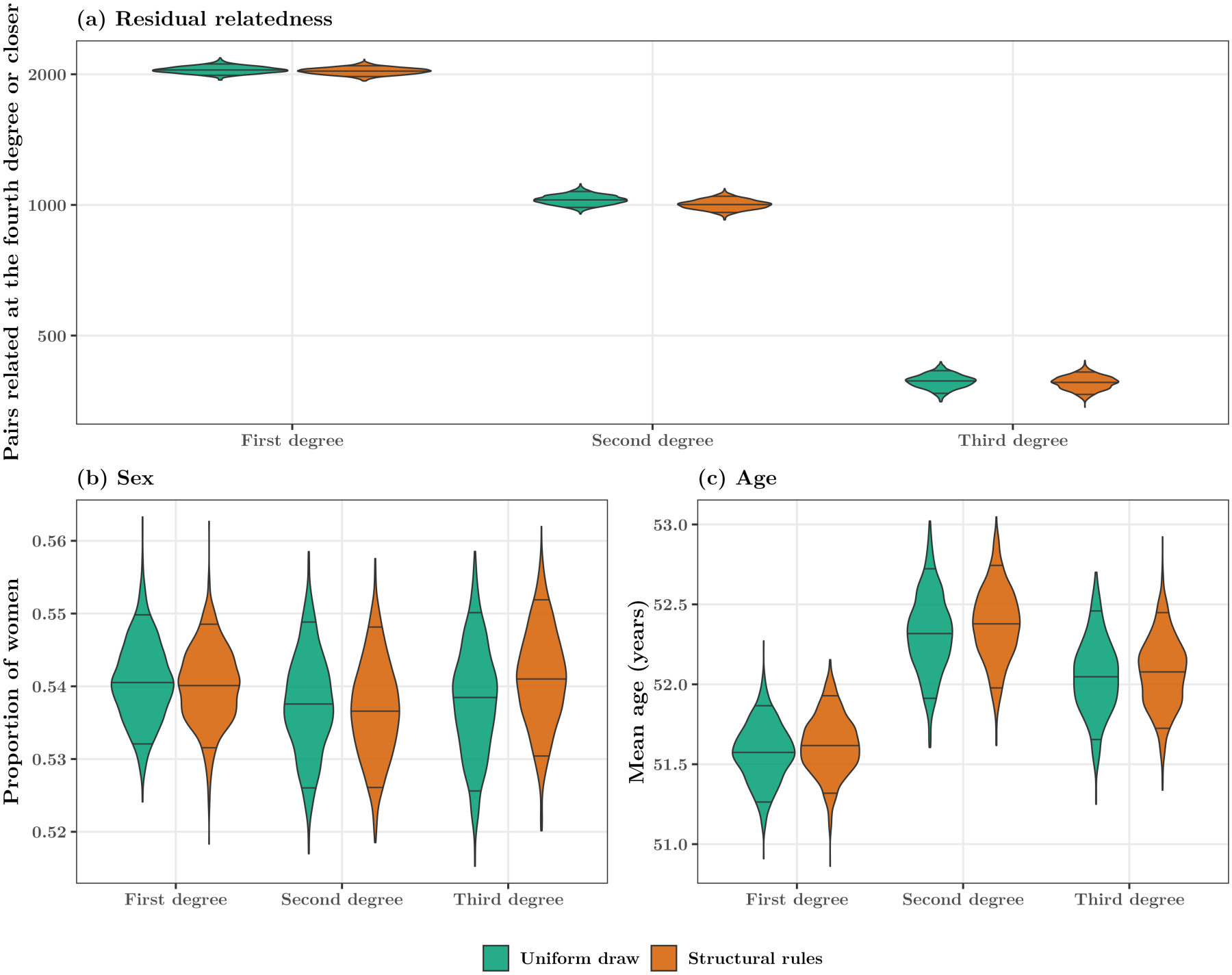
Variation of the selections in the INGI-FVG cohort: 1,000 selections at each threshold, by uniform draw and by the structural rules with different seeds; lines in the violins mark the 5th, 50th and 95th percentiles. (a) Number of selected pairs with an estimated kinship of at least 0.0221, the cut-off of the fourth degree (logarithmic scale). (b) Proportion of women among the selected. (c) Mean age at sampling of the selected.

## Notes

https://CRAN.R-project.org/package=RedKinNet

https://github.com/PaoloDalena/RedKinNet

https://doi.org/10.5281/zenodo.24499856

https://github.com/PaoloDalena/RedKinNet-paper

https://doi.org/10.5281/zenodo.25391937

### Competing Interest Statement

The authors have declared no competing interest.

